# A self-evolving agentic AI system for spatial multi-omics analysis

**DOI:** 10.64898/2026.11.28.769826

**Authors:** Yilong Qu, Yan Cui, Nicholas Konz, Yinuo Xu, Sheng Wang, Tianlong Chen, Yanxiang Deng, Qi Long

## Abstract

Agentic AI systems have shown promising capability in bioinformatics and genomics analysis, however, their capacity is limited to automating standard pipelines for well-established assays and tasks. Genomics assay technologies advance rapidly to profile more molecular readouts at finer spatial resolution, faster than existing agentic AI systems can adapt. We present ConTexture, a self-evolving agentic AI framework designed to adapt to new spatial multi-omics assays beyond the training data of its backbone large language model (LLM), by autonomously composing analysis procedures through skill evolution and expanding its environment with new bioinformatics tools. Complementarily, we present CoAxBench, the first agentic benchmark for spatial multi-omics analysis, spanning 35 tasks across seven assay platforms. On CoAxBench, ConTexture passed every check on 81.0% of task runs, against 68.6% for the runner-up system, and it performed comparably to existing systems on four published single-omics and non-spatial benchmarks. On two new assay technologies, Slide-GoTags and Patho-DBiT, ConTexture reproduced the published analyses from their stated steps and proposed and tested biological hypotheses of its own, by autonomously adapting to the unseen assay technology and expanding its environment with suitable packages. Together, ConTexture and CoAxBench provide valuable tools for accelerating scientific discovery in complex spatial assays.

## Main

Spatial multi-omics technologies profile multiple molecular readouts on the same tissue section^1^, providing richer in-situ information than any single-omics assay and enabling inference on complex cellular mechanisms without assuming that separate experiments profiled comparable cells^2^. New spatial multi-omics assay technologies are advancing at a fast pace^3^, each with its own assay chemistry and statistical assumptions about its measurements, which make the analysis procedure of each assay unique^4,5^. Bioinformaticians conceive the analytical procedure for a new technology from experience, trial and error, and their knowledge of the specific assay. However, such expertise is scarce and can be hard to standardize^6^. In addition, new bioinformatics tools are also being developed rapidly, and a more suitable computational package may have gone unnoticed since a researcher last reviewed their toolkit. In general, analyzing such data can be challenging even for human experts.

Meanwhile, large language models (LLMs) have shown promising applications in biomedical research^7,8^. Recently, agentic AI systems, in which an LLM performs actions through recursive tool calling and inspection^9^, have been designed specifically for biomedical data analysis. They range from general-purpose biomedical agents^10^ to agents specialized for single-cell data^11^ and for spatial data^12^, as well as general coding agents such as Claude Code^13^ and mini-swe-agent^14^. These agentic systems can execute bioinformatics pipelines autonomously through curated tool sets and agent environments designed for bioinformatics tasks. They have demonstrated promising performance on traditional bioinformatics tasks, such as sequence alignment, differential expression analysis and cell-type annotation, for well-established assays such as bulk RNA-seq, single-cell RNA-seq and, in some cases, spatial transcriptomics, where standardized analysis procedures exist.

Most existing agentic systems operate in an environment that is fixed before the analysis begins. For example, Biomni uses a fixed set of tools, software and databases^10^, CellVoyager runs its analyses in a fixed Jupyter kernel containing single-cell packages^11^, and SpatialAgent calls a dedicated set of spatial analysis tools^12^. Designing agentic systems with a fixed environment ensures robustness and traceability. However, when it comes to analyzing complex multi-omics data, existing agentic systems often lack the ability to conceive proper analysis procedures, because of gaps in their tool sets and the limited knowledge of a backbone LLM bounded by its training cutoff^15^. These limitations are less problematic when analyzing well-established assays, such as the tasks in the LatchBio agent benchmarks^16,17^, BiomniBench-DA^18^ and OmicBench^19^, but they can be critical when an agent encounters a newly developed, spatially resolved multi-omics dataset. However, to our knowledge, no existing agent benchmark targets spatial multi-omics assays specifically, leaving current agentic systems under-evaluated in this regard.

Here we present ConTexture, a self-evolving agentic AI system adaptable to new spatial multi-omics assays, and CoAxBench, the first agentic benchmark that targets spatial multi-omics tasks. ConTexture adopts the CodeAct design^20^, in which the action space of the agent is executable code instead of tool calls. This design concentrates the system’s capability in skills, which are reusable procedures provided to the system as injected prompts that weakly guide the agent’s behavior^21^. To adapt to new spatial multi-omics assays, ConTexture builds on our observation that the analysis procedure of a new assay is rarely new in every respect; rather, it combines the analysis procedures for each modality with additional handling rules specific to the assay, to meet its statistical assumptions. For example, an imaging-based assay measures a targeted panel of genes, which breaks the whole-transcriptome assumption behind highly variable gene selection and genome-wide enrichment tests. ConTexture autonomously carries out this skill-level composition, which we call skill evolution: it combines existing single-modality skills with transformations that describe how the analysis changes between platforms into a skill for analyzing the new assay technology. In addition, if the analysis requires a computational tool that the environment lacks, ConTexture expands its environment by searching online and installing the package it ranks highest. Both mechanisms rely on the CodeAct design, which frees the system from a fixed set of tools and enables adaptation to complex spatial multi-omics assays. Additional components work as guardrails to ensure the robustness of ConTexture on bioinformatics tasks, including a set of 15 default skills, planning, an adaptive topology and provenance recording.

To evaluate ConTexture on the tasks it is designed for, we built CoAxBench. It comprises 35 tasks built from 13 published datasets covering multi-modal pairs, including RNA with chromatin accessibility, RNA with surface protein and RNA with histone marks, as well as RNA expression across different technology platforms. The tasks are graded deterministically against references derived from the source publications and their deposited results.

We systematically compared ConTexture on CoAxBench with Biomni, Claude Code and mini-swe-agent, all running on the same backbone LLM. We then performed the same comparison on four published agent benchmarks of single-modality or non-spatial multi-omics tasks. We show that ConTexture, run in a fixed agentic environment and skill library, had the highest full-pass rate on CoAxBench, while performing comparably to existing systems on the published benchmarks. We then attributed the performance of ConTexture to its components by ablation and tested its performance with different backbone LLMs. Finally, we applied ConTexture to two recent spatial multi-omics assays, Slide-GoTags and Patho-DBiT, the former published after the training cutoff of the backbone LLM used, to demonstrate the ability of ConTexture to adapt to unseen, future assay technologies through skill evolution and autonomous method discovery. We show that ConTexture can better reproduce the source publication’s analysis from high-level instructions compared with ConTexture with its fixed configuration and with other baseline systems, and can conceive biologically meaningful hypotheses and validate them to reach new conclusions. ConTexture is freely available on GitHub (https://github.com/anthony-qu/ConTexture) and includes a web interface for ease of use. CoAxBench is freely available on Hugging Face (https://huggingface.co/datasets/anthony-qqq/CoAxBench).

## Results

### ConTexture workflow

ConTexture takes as input a natural-language research task and the path to the input dataset (Fig. 1a), and performs the analysis autonomously in five steps (Fig. 1b). A data reporter agent starts by investigating the input dataset and reasoning about the assay technology and the modality structure. If the data come from a technology that is not covered by the 15 default analysis skills (Fig. 1a), the skill maker agent is triggered to compose a skill for it by skill evolution (Methods). Then, given the research goal, a planner agent writes a step-by-step analysis plan and, based on the plan, checks whether any step needs a method that the agent’s environment lacks. If a method is needed, the method discovery agent finds candidate packages, ranks them by their fitness and installs its top choice. Finally, the main analysis agent carries out the plan and completes the analysis.

**Figure 1.**
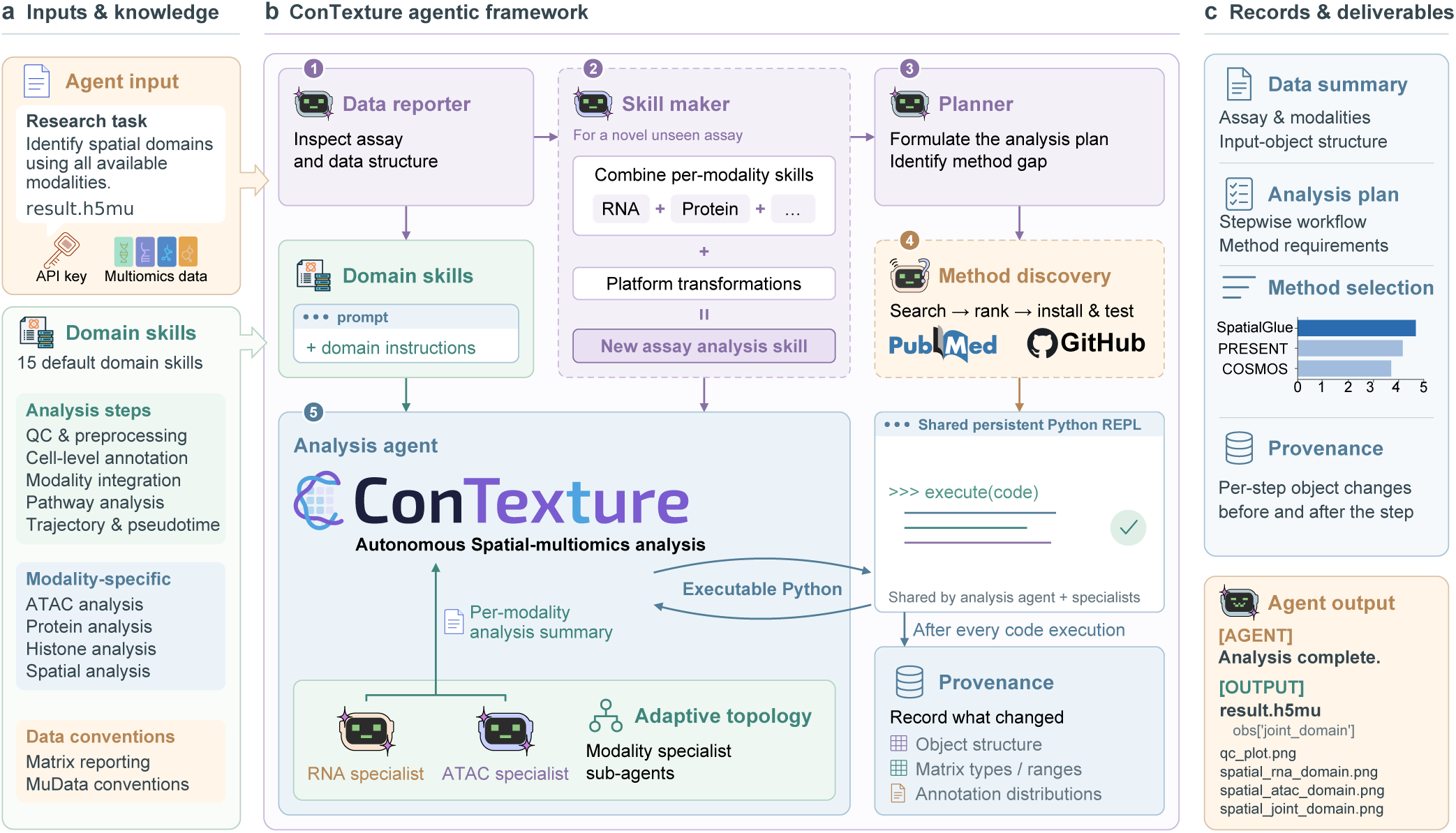
Overview of ConTexture. **a**, Inputs and knowledge: a research task, a multi-omics dataset, an API key for the backbone LLM model, and the 15 default domain skills, grouped into analysis steps, modality-specific analyses and data conventions. **b**, The ConTexture framework, with its agents numbered in the order they run: (1) the data reporter inspects the assay and the data structure; (2) for an assay that no skill covers, the skill maker combines per-modality skills with platform transformations into a new skill; (3) the planner writes the analysis plan and identifies any missing method; (4) the method discovery agent searches the literature and GitHub, ranks the candidates, and installs and tests its choice; and (5) the main analysis agent carries out the plan in executable Python, guided by the domain skills. The main agent shares a persistent Python session with the modality-specific specialists, which the adaptive topology dispatches only for multi-modal data, and provenance recording reports how each data object changed after every code execution. **c**, Records and deliverables of a run: the data summary, the analysis plan, the method ranking, the provenance record and the agent’s output.

#### Domain skills and skill evolution

Skills are reusable analysis templates, stored as Markdown files, that provide high-level guidance for an analytical step^21^. ConTexture has 15 built-in domain skills covering the common steps of a bioinformatics analysis (Fig. 1a), as well as some modality-specific handling rules. If the data reporter finds that the input data come from a new assay technology not covered by any of the 15 default skills, the skill maker agent combines per-modality skills and transformation skills to compose the analysis skill for the new assay technology (Fig. 1b; Methods).

#### Planning and method discovery

The planner agent conceives a step-by-step analysis plan based on the research goal. From the plan, the planner agent also reasons about whether any step would require a method that is missing from the agent’s environment. For each such gap, the method discovery agent searches the literature through Europe PMC^22^ and code repositories on GitHub, ranks the candidates by their fitness to the gap (Fig. 1c), and installs and tests its top choice. Upon successful testing, the method becomes available in the agent’s environment, and the analysis agent is made aware of it for the subsequent analysis (Methods).

#### Adaptive topology

During the analysis, ConTexture spawns per-modality specialist agents when the input data are multi-omics. These specialist agents work on the same data in memory as the main analysis agent, which gathers their per-modality summaries as context for the subsequent analysis (Fig. 1b). This design mimics how a bioinformatician inspects each modality separately before making integrated decisions on the downstream analysis^23^.

#### Provenance recording

Bioinformatics analysis procedures often modify a data object in place, which makes them highly sensitive to the order of steps and to the state of the data. For example, a missing or repeated normalization produces a wrong result without raising any error. To address this specifically, ConTexture has a provenance recording mechanism that reports to the agent’s context how each data object changed after every step (Fig. 1c; Methods; Supplementary Note 4), so that the main analysis agent can check the change against its expectation to ensure correct execution.

### External benchmarks

Existing agent benchmarks for bioinformatics tasks focus either on well-established assay technologies with single-modality data or on multi-omics data without spatial context. We tested ConTexture on four such benchmarks with three baseline systems: Biomni, Claude Code harness, and mini-swe-agent. In every benchmark comparison, ConTexture ran with a fixed agentic environment and skill library, so that the runs are repeatable and measure the basic analytical competence of the system. The two adaptive features are evaluated separately in the case studies later (Figs. 4 to 6) against this fixed configuration (Supplementary Table 1, sheet 10).

On the publicly available subsets of scBench^16^ and SpatialBench^17^ (Methods), ConTexture passes 38.9% and 41.7% of tasks, respectively, a performance comparable to that of current agentic systems (Fig. 2a,b; Supplementary Table 1). Because the input data of these two benchmarks are single-modality `.h5ad` files, we were also able to test CellVoyager^11^ and SpatialAgent^12^, which can only take single-modality data as input. Since neither system is compatible with `deepseek-v4-flash`, we compared each with ConTexture on `claude-sonnet-4-5`^24^ instead: ConTexture passes 50.0% of scBench tasks against 11.1% for CellVoyager, and 31.2% of SpatialBench tasks against 16.7% for SpatialAgent (Fig. 2a,b). Compared with the precomputed results that LatchBio released for 16 model-harness combinations, ConTexture scored above all of them on SpatialBench, while showing reasonable performance on scBench with a less capable backbone LLM, `deepseek-v4-flash` (Fig. 2c).

**Figure 2.**
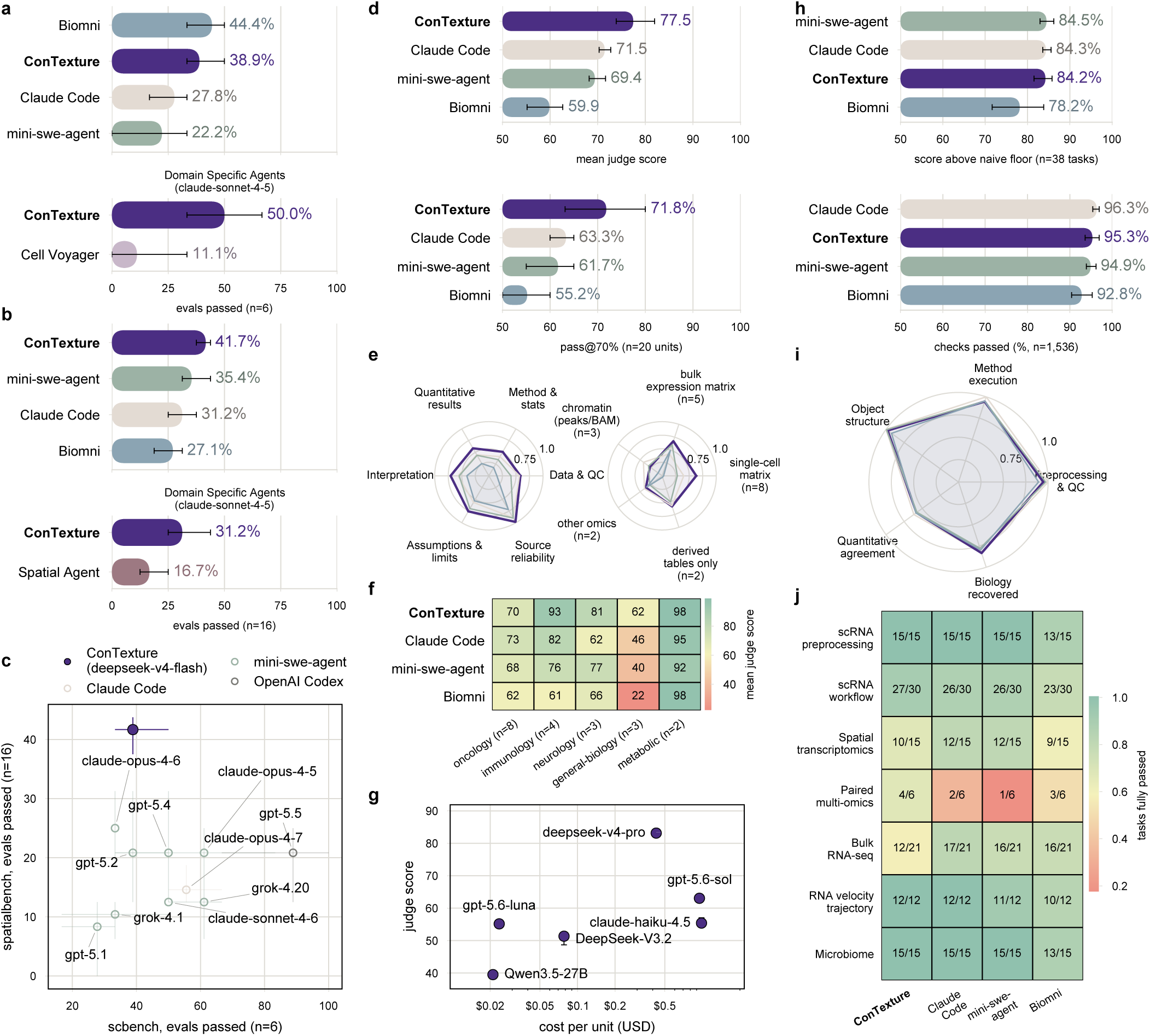
Performance on published agent benchmarks. **a,b**, Share of tasks passed on the public tasks of scBench (**a**, *n* = 6) and SpatialBench (**b**, *n* = 16), below each, ConTexture against CellVoyager or SpatialAgent on `claude-sonnet-4-5`. **c**, ConTexture against the released results of 16 model-harness combinations on the same tasks. **d**, BiomniBench-DA mean judge score (top) and share of tasks scoring at least 70 (bottom), over the 20 tasks whose input is a molecular data matrix. **e**, BiomniBench-DA by judged aspect (left) and by input type (right). **f**, BiomniBench-DA mean judge score by disease domain. **g**, BiomniBench-DA judge score of ConTexture against mean cost per task on six backbone models, one run each. **h**, OmicBench score above each task’s naive floor (top) and share of checks passed (bottom), over 38 tasks. **i**, OmicBench by check dimension. **j**, OmicBench tasks fully passed, by task layer. Unless stated, every system ran on `deepseek-v4-flash` with three replicates; bars show the mean and error bars the range across replicates.

BiomniBench-DA^18^ is an agentic benchmark, graded by an LLM judge^25^, that covers a wide range of biomedical tasks. Because ConTexture is built for spatial multi-omics data analysis, the BiomniBench-DA tasks that focus on clinical and epidemiological inference, genome-wide association studies (GWAS) or immune receptor repertoire analysis are not within its scope, and we therefore excluded them from the comparison (Methods; Supplementary Note 1). On the 20 tasks whose input is a molecular data matrix, ConTexture reached a mean judge score of 77.5, against 71.5 for Claude Code, 69.4 for mini-swe-agent and 59.9 for Biomni. In terms of the share of tasks passing the 70-point threshold, ConTexture passed 71.8% of the task runs, compared with 63.3% for the runner-up system (Fig. 2d). When the BiomniBench-DA results were stratified by the aspects the LLM judge scores and by the type of input data, ConTexture was ahead of or level with the other systems on every grading aspect, and showed particular strength when the input data are an expression matrix, which is what ConTexture is designed for (Fig. 2e), whereas it trailed on one disease domain, oncology (Fig. 2f). We then ran ConTexture on different backbone LLM models to record the cost-effectiveness and scaling of each model: `deepseek-v4-pro` reached a mean judge score of 83.2 at $0.43 per task, the highest of the six backbone models, whereas weaker models such as `Qwen3.5-27B` cost the least, $0.021 per task (Fig. 2g).

OmicBench^19^ is an agentic benchmark that focuses on genomics analysis, spanning bulk RNA-seq, single-cell RNA-seq, spatial transcriptomics and some multi-omics tasks without spatial context. The performance of ConTexture was indistinguishable from that of the other systems, with uniformly high scores of 84.2%, 84.3% and 84.5% above the naive floor for ConTexture, Claude Code and mini-swe-agent (Fig. 2h,i), which suggests that this benchmark may be saturated. When the performance is stratified by task type, ConTexture fully passed 4 of the 6 runs of the two paired multi-omics tasks, which its design particularly targets, against at most 3 for the other systems (Fig. 2j). Note that the input formats of neither BiomniBench-DA nor OmicBench are compatible with CellVoyager and SpatialAgent, so we excluded these two systems from these benchmarks.

### CoAxBench: a benchmark for spatial multi-omics tasks

To evaluate ConTexture on the tasks it is designed for, we present CoAxBench, the first agent benchmark for spatial multi-omics tasks. CoAxBench comprises 35 tasks built from 13 published spatial multi-omics datasets^26–32^, and spans seven assay technologies across diverse task types (Fig. 3a). These tasks cover modality pairs including RNA and chromatin accessibility, RNA and surface protein, and RNA and histone marks, as well as the transcriptome profiled by different assay technologies. Every task has one to four deterministic checks graded against the source publication’s deposited results (Methods; Supplementary Table 1). We report the share of tasks that pass every check, as well as the mean task score, defined as the share of checks that each task passes, averaged over tasks. Unless otherwise specified, every system ran on `deepseek-v4-flash`^33^ as the backbone LLM model, so that the comparison is between harnesses on the same backbone model.

**Figure 3.**
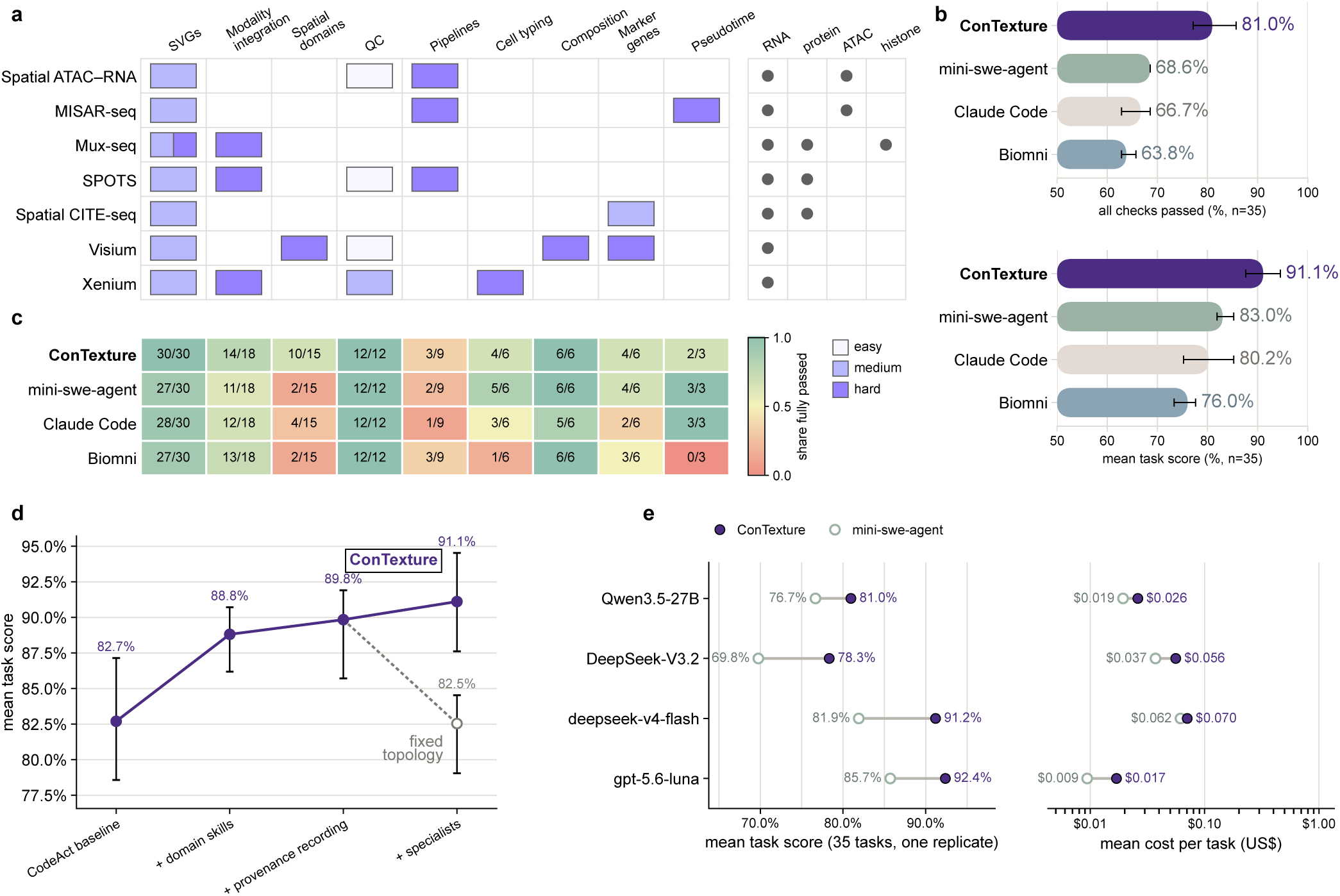
Performance on CoAxBench. **a**, Tasks by assay platform and task type, shaded by difficulty (a split box holds tasks of two difficulties), and the modalities measured on each platform. **b**, Share of tasks with every check passed (top) and mean task score (bottom). **c**, Task runs with every check passed, by task type. **d**, Ablation: mean task score as components are added one at a time to a CodeAct baseline, ending in either the adaptive topology (ConTexture) or a fixed multi-agent topology (dotted). **e**, Mean task score (left) and mean cost per task (right, log scale) of ConTexture and mini-swe-agent on 4 backbone models. Unless stated, every system ran on `deepseek-v4-flash` over the 35 tasks with three replicates. Error bars show the performance range across replicates.

**Figure 4.**
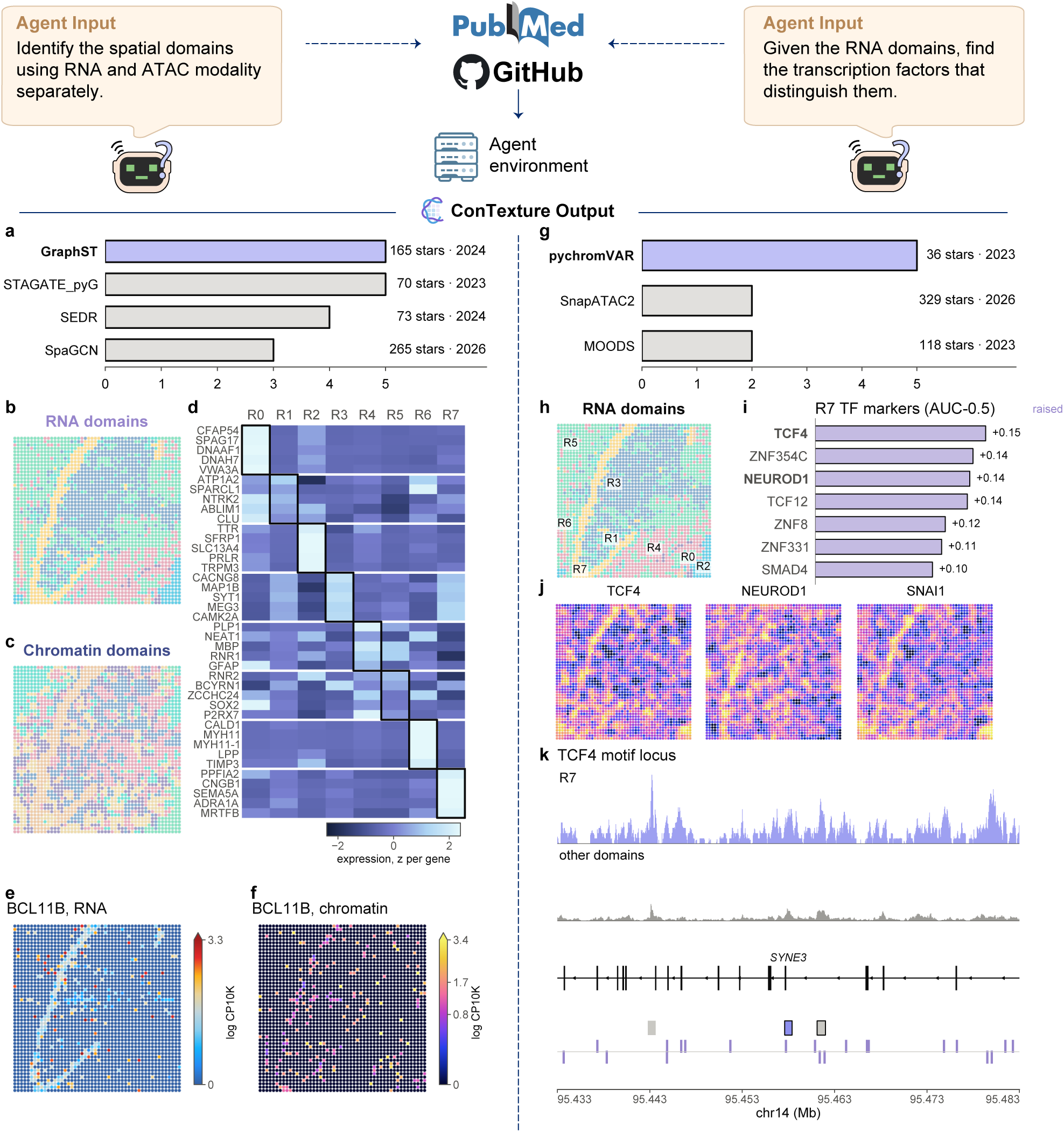
Method discovery on a human hippocampus spatial ATAC-RNA-seq section. Top, the two tasks: find the spatial domains of the section from each measurement on its own, eight from RNA and seven from chromatin accessibility (left), and find the transcription factors that distinguish the RNA domains (right). For each task, the method discovery agent searched the literature and GitHub for a method to install. **a–f**, Task 1. **a**, The four highest-ranked candidate methods by fitness score, with repository stars and year of last update. GraphST was chosen and installed. **b**, RNA domains, light yellow is the granule cell layer. **c**, Chromatin domains, light orange is the granule cell layer. **d**, Top marker genes of each RNA domain, from the system’s own marker table. **e,f**, BCL11B, a marker of the granule cell layer (domain R7), per spot: the RNA (**e**) and the chromatin accessibility (**f**). **g–k**, Task 2, with the RNA domains of task 1 as input. **g**, the top candidate method, pychromVAR, was installed. **h**, The RNA domains supplied to ConTexture as input. **i**, The seven transcription factors called for domain R7, ranked by effect size (area under the curve minus 0.5). **j**, Motif activity of TCF4, NEUROD1 and SNAI1, smoothed over each spot’s six nearest neighbors. **k**, Accessibility in domain R7 vs. rest of the tissue for the TCF4 motif peak in SYNE3.

### CoAxBench results

We compared ConTexture with the same three baseline systems that can accept multi-modal input, namely Biomni^10^, the Claude Code harness^13^ and mini-swe-agent^14^, on all 35 tasks with three replicates each. As on the external benchmarks, ConTexture ran in its fixed configuration (Methods). ConTexture passed every check on 81.0% of the tasks, against 68.6% for mini-swe-agent, 66.7% for the Claude Code harness and 63.8% for Biomni. ConTexture also reached a mean task score of 91.1%, against 83.0% for the runner-up system (Fig. 3b; Supplementary Table 1). Stratifying the results by task type shows that the advantage of ConTexture is concentrated on spatial domain identification, where ConTexture fully passed 10 of 15 task runs, whereas each of the other systems fully passed at most 4 (Fig. 3c).

We then performed an ablation study to attribute the performance gain to individual components of ConTexture. We added the components one at a time to a simple CodeAct baseline and measured the performance on CoAxBench with three replicates for each variant (Fig. 3d; Supplementary Table 1). The domain skills explained the largest gain in performance, raising the mean task score from 82.7% to 88.8%, and the provenance recording mechanism raised it further to 89.8%. ConTexture spawns modality specialist subagents upon seeing multi-modal input data; however, fixing the multi-agent topology regardless of the data structure lowered the score to 82.5%, whereas letting the system determine its topology adaptively raised it to 91.1%, which is the version that ConTexture uses. The drop in performance under a fixed topology is consistent with the view that a multi-agent topology helps only when the subtasks are orthogonal and independent^34^. Finally, we repeated CoAxBench for ConTexture and mini-swe-agent on four backbone models (Fig. 3e): `deepseek-v4-flash`, `DeepSeek-V3.2`^35^, `gpt-5.6-luna`^36^, and `Qwen3.5-27B`^37^. The harness of ConTexture added 4.3 to 9.3 percentage points of mean task score on each of them.

### Method discovery

ConTexture depends on skill evolution and method discovery to adapt reliably to future assay technologies, so we used the following real datasets, generated by relatively new assay technologies, to showcase these features and the behavior of ConTexture in a harder setting. We tested skill evolution and method discovery in three case studies with two kinds of goal: A reproduction goal states the analysis steps of the source publication, and tests whether ConTexture can carry out a specified analysis faithfully on an assay that no default skill covers, and a new-discovery goal tests whether ConTexture can propose a hypothesis, test it and draw conclusions based on the data.

We provided two linked tasks to ConTexture on a human hippocampus spatial ATAC-RNA-seq dataset^26^ (Fig. 4, top): identifying the spatial domains from both modalities, and identifying the transcription factor (TF) signature of each domain it identified. Carrying out these two tasks properly requires specialized computational tools for spatial domain calling and spatial TF analysis, none of which exist in the default agent environment, so ConTexture needs to trigger the method discovery agent to obtain them.

For the spatial domain task, ConTexture found and compared four candidates: GraphST^38^, STAGATE^39^, SEDR^40^ and SpaGCN^41^, and installed GraphST as its final choice (Fig. 4a), a method for spatial domain calling based on graph neural networks. ConTexture then applied GraphST and recovered 8 domains based on the RNA expression and 7 domains based on the chromatin accessibility (Fig. 4b,c), whose marker genes match known regions of the hippocampus (Fig. 4d). The granule cell layer (GCL, yellow in Fig. 4b) is visible in both the RNA and the ATAC domain maps. We then visualized BCL11B in both the RNA modality and the ATAC modality, a marker gene of the GCL mentioned by the source publication that is switched on in granule cells (Fig. 4e,f), and its spatial pattern tracks that of the granule cell layer.

We then asked ConTexture which TFs define these spatial domains with the strongest signal. ConTexture found and compared 3 candidates and chose pychromVAR^42,43^ (Fig. 4g). ConTexture analyzed all domains (Fig. 4h), but we focused on the GCL region (R7) for visualization. Using this package, ConTexture made 7 calls of raised TF motif activity based on the area under the curve (AUC) above chance for identifying this region (Fig. 4i). The calls include NEUROD1 and SNAI1 (Fig. 4j), which are the two TFs highlighted by the source publication. In addition, ConTexture identified the strongest marker TF of R7 as TCF4, a neurogenic basic helix-loop-helix factor that forms dimers with NEUROD1^44,45^. To validate this finding, we drew a track plot of the deposited fragments around a TCF4 motif peak in SYNE3, which showed elevated accessibility in R7 relative to the other domains (Fig. 4k).

### Skill evolution on Slide-GoTags

Skill evolution and method discovery free the analysis capacity of ConTexture from the training data of its backbone LLM. To test this behavior, we ran ConTexture with `claude-opus-5`^46^, with a reported training cut-off of May 2026, on data generated by a later technology, Slide-GoTags^47^, whose peer-reviewed publication appeared in July 2026 (Methods). We asked two linked questions: to reproduce the original publication’s analysis given high-level step instructions, and to propose new biological hypotheses, test them and draw conclusions.

In this Slide-GoTags dataset of four sections of a human clear cell renal cell carcinoma, the assay measures, for each nucleus in situ, the gene expression, the genotype at a chosen tumor mutation (NSUN5 p.Q18K) in tumor cells, and the T-cell receptor (TCR) sequence in T cells (Fig. 5, top; Methods). Because Slide-GoTags is a new assay technology not covered by the 15 default skills, skill evolution was triggered and composed its analysis skill from the RNA, mutation and TCR skills and the transformation skill from single-cell assay to nucleus-level assay.

**Figure 5.**
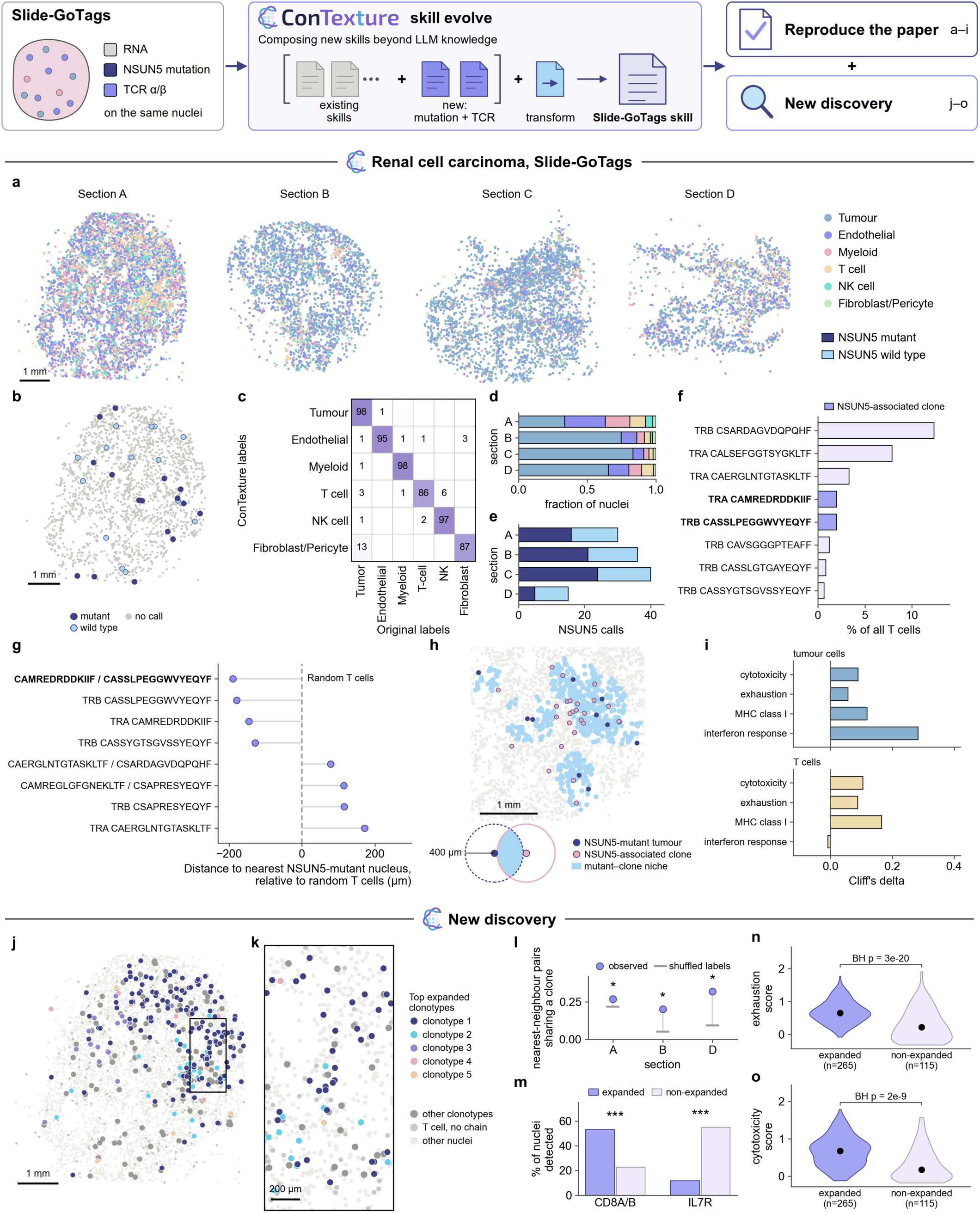
Skill evolution on Slide-GoTags, human renal cell carcinoma. Top, the assay, the skill ConTexture composed for it and the two tasks. **a–i**, Reproduction of the published analysis. **a**, Cell-type annotations in the four sections. **b**, NSUN5 p.Q18K calls in the tumor nuclei of section A. **c**, Agreement of ConTexture’s cell types with the authors’ held-out labels, as the percentage of each row. **d**, Cell-type composition of each section. **e**, NSUN5 calls per section. **f**, Share of T cells carrying each of the eight most common receptor chains, the two chains of the NSUN5-associated clone are in bold. **g**, Median distance from the nuclei of each chain or chain pair to the nearest NSUN5-mutant nucleus, minus the same median for random T cells. Only the top row, the NSUN5-associated clone, has adjusted *p <* 0.05. **h**, The mutant–clone niche in section A: nuclei within 400 *µ*m of both an NSUN5-mutant nucleus and a nucleus of the NSUN5-associated clone. **i**, Gene-program scores inside against outside the niche, as Cliff’s delta, for tumor cells (top) and T cells (bottom). **j–o**, New discovery. **j**, The five most expanded clonotypes in section A. **k**, The area boxed in **j**. **l**, Share of T cells whose nearest T-cell neighbor carries the same clonotype, observed and with shuffled labels. **m**, Detection of CD8A or CD8B and of IL7R in T cells of expanded and non-expanded clones (Fisher’s exact test). **n,o**, Exhaustion (**n**) and cytotoxicity (**o**) scores of the same cells, pooled over sections. Asterisks mark adjusted *p <* 0.05 (*) and *p <* 0.001 (***).

**Figure 6.**
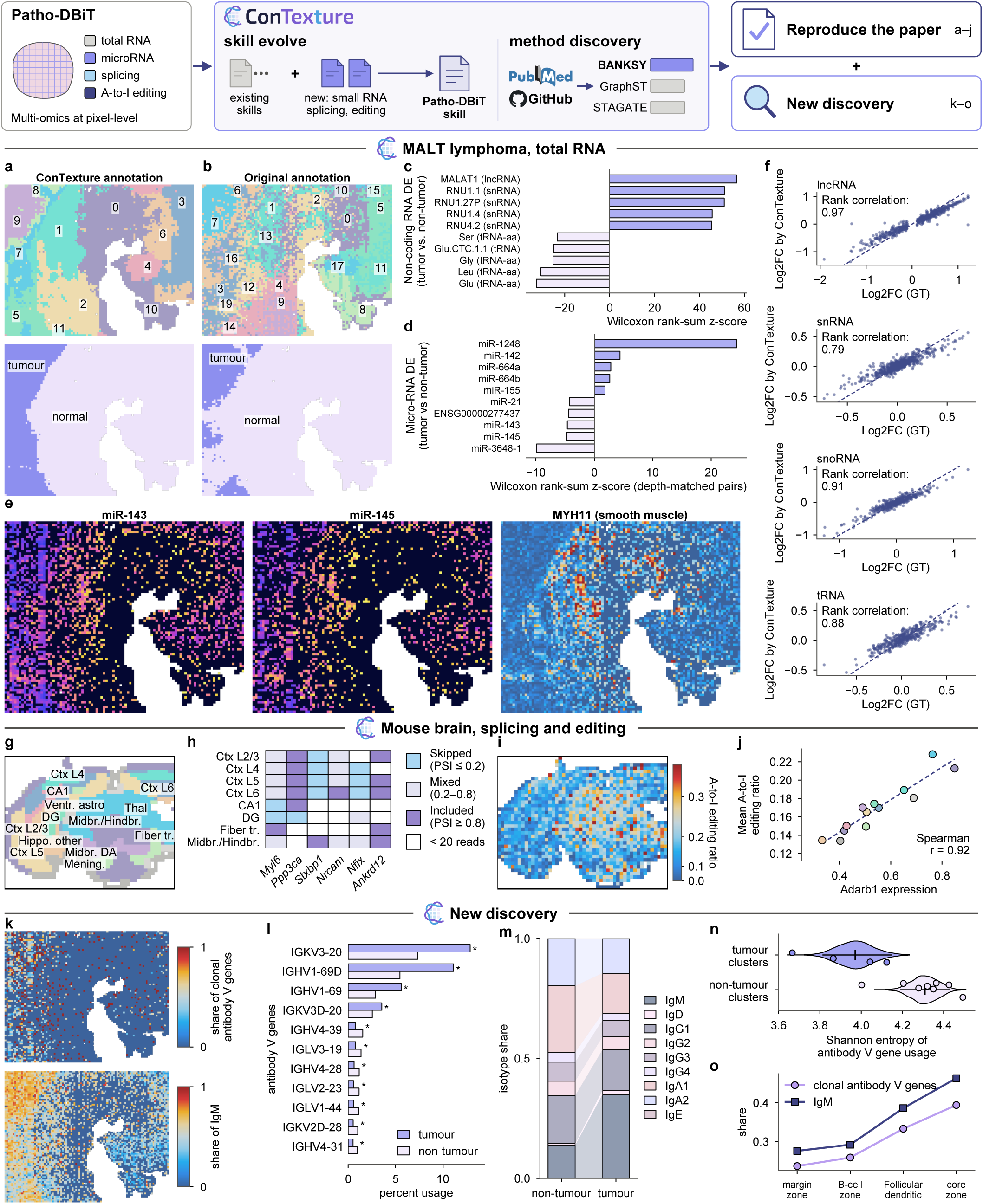
Skill evolution on Patho-DBiT datasets. Top: the modality structure of the assay and the skill ConTexture composed for it, the clustering methods ranked highest by the method discovery agent, and the two tasks. **a–f**, Reproduction on a mucosa-associated lymphoid tissue (MALT) lymphoma section. **a,b**, Clusters (top) and tumor vs. normal regions (bottom) from ConTexture (**a**) and from the authors, held out from the system (**b**). **c**, Non-coding RNAs that differ most between tumor and non-tumor pixels, as Wilcoxon rank-sum z-scores. **d**, MicroRNAs that differ most, over depth-matched pixel pairs. **e**, miR-143, miR-145 and the smooth-muscle marker MYH11. **f**, Tumor against non-tumor log_2_ fold changes from ConTexture’s tumor call against the published values, by RNA class, with rank correlations. **g–j**, Reproduction on a mouse brain section. **g**, Brain regions. **h**, Exon inclusion of six genes by region, as percent spliced in. **i**, A-to-I editing ratio per pixel. **j**, Mean editing ratio against Adarb1 expression across 13 regions. **k–o**, New discovery on the lymphoma section. **k**, Share of clonal antibody V genes (top) and of IgM (bottom) per pixel. **l**, Antibody V-gene usage in tumor and non-tumor pixels, asterisks mark *q <* 0.05. **m**, Isotype composition of tumor and non-tumor pixels. **n**, Shannon entropy of antibody V-gene usage in tumor and non-tumor clusters. **o**, Clonal V-gene and IgM share from the tumor margin to its core.

For the reproduction task, ConTexture annotated cell types using the RNA modality (Fig. 5a,d), in agreement with the authors’ held-out labels on 96% of labeled nuclei (Fig. 5c, Supplementary Table 1). From the mutation measurements, it called 66 NSUN5-mutant tumor cells across the four sections, exactly the number reported by the original analysis (Fig. 5b,e). From the TCR readouts, ConTexture built a clonotype table (Fig. 5f) and, without being told which receptor the authors had identified, ranked the clonotypes by their proximity to NSUN5-mutant tumor cells. It nominated as the NSUN5-associated clone a pair of alpha and beta chains whose T cells lie closer to NSUN5-mutant tumor cells than random T cells do (adjusted *p* = 0.025; Fig. 5g), and whose alpha chain is the receptor that the authors showed experimentally to recognize the NSUN5 neoantigen^47^. ConTexture then identified the region in mutual spatial proximity to both an NSUN5-mutant tumor cell and a T cell of the NSUN5-associated clone as the mutant–clone niche (Fig. 5h; Methods). Within this niche, ConTexture found tumor cells with a stronger interferon response and more MHC class I, and T cells with more MHC class I, with elevated cytotoxicity and exhaustion scores (Fig. 5i), indicating T cells actively recognizing and attacking the tumor in this region.

In the new-discovery run, ConTexture hypothesized that T cells of expanded clonotypes lie together in patches and represent distinct T-cell states. It first identified the top expanded clonotypes, which showed visual co-localization in situ (Fig. 5j,k). ConTexture then tested this claim quantitatively by comparing the frequency with which a T cell’s nearest T-cell neighbor belongs to the same clone against a null distribution in which clone labels are randomly shuffled, and confirmed the co-localization pattern (Fig. 5l; Methods). ConTexture then compared T cells of expanded clones with those of non-expanded clones, and found that expanded clones have higher exhaustion and cytotoxicity signatures (Fig. 5n,o) and are more enriched for CD8 cytotoxic T cells, whereas non-expanded clones are enriched for resting memory-like T cells (Fig. 5m).

### Skill evolution on Patho-DBiT

We then applied ConTexture to another dataset, generated by Patho-DBiT^48^, which measures RNA expression, microRNA, splice-junction inclusion and A-to-I editing events together with spatial context. We focused our analysis on a section of mucosa-associated lymphoid tissue (MALT) lymphoma and a mouse brain section, each of which profiles a different subset of the modalities mentioned above. Similarly, we asked ConTexture to reproduce the analysis steps of the source publication and to derive new biological findings from the data. These tasks require ConTexture not only to compose the analysis skill for the Patho-DBiT assay, but also to install new methods into the agent environment to perform certain steps (Fig. 6, top).

In the reproduction run, ConTexture used the newly installed method BANKSY^49^ to cluster the pixel-level multi-omics data into spatial domains, and identified tumor regions from the cluster labels (Fig. 6a). The results of ConTexture largely agree with the authors’ deposited labels but show more spatial contiguity, likely because the source publication used a clustering method that does not account for spatial information (Fig. 6b). ConTexture then compared all non-coding RNA classes between tumor and non-tumor regions (Fig. 6c), and the fold changes from its tumor call agree with the published results at rank correlations of 0.97, 0.79, 0.91 and 0.88 for lncRNA, snRNA, snoRNA and tRNA, respectively (Fig. 6f). ConTexture then computed the differentially expressed microRNAs in tumor regions (Fig. 6d) and, for the two smooth-muscle microRNAs named in the goal, miR-143 and miR-145, recovered their strong co-localization with the smooth-muscle regions (Fig. 6e), in agreement with the source publication and with the previous understanding that both microRNAs function to keep smooth muscle cells in their mature, contractile state^50^.

On the mouse brain section, ConTexture resolved 13 regions and recovered the region-specific exon inclusion patterns of the two genes it was asked to locate, Myl6 and Ppp3ca, which the source publication reported as main findings (Fig. 6g,h). ConTexture then mapped A-to-I editing in situ (Fig. 6i) and, among the three editing enzymes named in the goal, identified Adarb1 as the one whose expression tracks the mean editing ratio across regions (Spearman’s *ρ* = 0.92; Fig. 6j), as expected, because the ADAR2 enzyme encoded by Adarb1 converts adenosine to inosine in double-stranded RNA^51^.

Each B cell builds its antibody from one variable (V) gene segment for the heavy chain and one for a light chain of either the kappa or the lambda type, and produces one antibody class (isotype), such as IgM, IgA or IgG^52^. In the new-discovery run, ConTexture proposed that, because a tumor grows by replication from a single cell, the tumor B cells would form one homogeneous clone with consistent usage of antibody V genes, an enriched IgM isotype and kappa light-chain restriction^53^. ConTexture found that the antibody V-gene usage of the tumor is concentrated in a few V genes, whereas it is more evenly distributed in non-tumor regions (Fig. 6k,l,n), with a higher share of the IgM isotype that rises from the tumor margin to its core (Fig. 6k,m,o). ConTexture refuted the claim that the tumor B cells preferentially use the kappa light chain, upon observing no significant difference in kappa-chain usage between the tumor and the surrounding tissue, demonstrating that it is able to hold back its own hypothesis based on rigorous data validation.

Together, the case studies of method discovery and skill evolution demonstrate the capacity of ConTexture to adapt to new assays beyond the training cutoff of its backbone LLM. ConTexture uses these features to better reproduce the original papers’ analyses (Supplementary Table 1) when given their steps and to propose biologically meaningful hypotheses, test them to make rigid conclusions. To our knowledge, no previous biomedical agent adapts in this way to an assay technology that its backbone model has not seen.

## Discussion

We showed that ConTexture is robust on complex spatial multi-omics analysis tasks and, on Slide-GoTags and Patho-DBiT, the former being an assay newer than the training data of its backbone LLM, skill evolution and method discovery improve the fidelity and correctness of its analyses. These self-evolving features depend on skill composition and method discovery, both of which are made possible by the CodeAct design philosophy of ConTexture. Many existing agentic systems for bioinformatics tasks are built around a fixed set of tools or a curated registry of contract-checked operations^10^, which ensures traceability and predictable behavior. ConTexture, on the other hand, gives more freedom to the underlying LLM by allowing free-form coding, while providing weak guidelines through context, prompting and skills. In particular, the main analysis agent of ConTexture has only three tools: one that executes the free-form Python code written by the LLM, one that retrieves relevant skills, and one that spawns modality-specific specialist subagents. The other agents of ConTexture, namely the data reporter, the planner, the method discovery agent and the skill maker, are instead supplied with fixed tools and restrictions, because we want the preparation steps to be robust and traceable, so that the main analysis agent can be provided with high-quality context to start with.

The choice of CodeAct for free-form coding follows a recent principle of agentic design, that more capable models should be allowed to act intelligently with less prescriptive engineering^14,54^. We believe that, as models evolve, ConTexture will scale better with more capable models than systems with more rigid, restrictive designs. However, relying fully on the backbone LLM can still be risky because of the non-zero chance of hallucination and context loss, even for the most capable models, and especially given the complexity of bioinformatics pipelines and spatial multi-omics datasets. We therefore designed guardrails that bound the behavior of ConTexture in two places: skills and provenance recording. Each skill file gives high-level guidelines on how to perform a task, with rationales for how to check input compatibility, choose parameters and deal with edge cases. These guidelines keep ConTexture on the right track while it explores options. Provenance recording specifically targets the step and state dependency of bioinformatics tasks, so that when a step produces an unexpected output, the analysis agent can quickly catch it and revise accordingly.

The design of ConTexture implies that its analytical competence comes mainly from skills, which is also confirmed by the ablation study on CoAxBench (Fig. 3d). This is what motivated us to implement self-evolution at the level of skills. Skill evolution by composition is inspired by how we, as bioinformaticians, approach a new multi-modality dataset: we find existing analysis pipelines for each individual modality from earlier and more established technologies, such as single-cell or even bulk assays, and combine them to make an educated guess about how the analysis of the new assay should proceed.

That said, a limitation of skill evolution by composition is that it can only infer the analysis of new assays that profile modalities seen before. If a completely new modality is profiled by some future assay, ConTexture would have no option but to rely on the backbone LLM to reason about its analysis. Nevertheless, newer assay technologies are often built on top of existing platforms such as Visium and Visium HD^55,56^, with modifications to the library construction that allow more modalities to be profiled^27,57^. In these cases, skill evolution can readily combine per-modality skills and equip ConTexture for the new assay.

## Methods

### CoAxBench Evaluation

We compared four agentic systems on every task: ConTexture, Biomni^10^, Claude Code^13^ and mini-swe-agent^14^. CellVoyager^11^ and SpatialAgent^12^ were excluded from CoAxBench, because they cannot accept a multi-omics object (.h5mu) as input. Every baseline system ran on the same backbone model, `deepseek-v4-flash`, because we want to compare harnesses rather than models. To measure the effect of the backbone model itself, we repeated CoAxBench for ConTexture and mini-swe-agent on six backbone models (Fig. 3e), and BiomniBench-DA for ConTexture on six backbone models besides `deepseek-v4-flash` (Fig. 2g).

### CoAxBench tasks

CoAxBench consists of two task sets. The co-assay set has 23 tasks over 10 data objects and eleven task families: end-to-end pipeline reproduction, spatially variable genes, cross-modal protein concordance, cross-mark concordance, cross-assay bin concordance, cell-type annotation and region annotation against the source authors’ own labels, marker recovery, marker enrichment, pseudotime ordering and a factual readout. The cross-platform set has 12 tasks over 5 data objects and nine task families: spatial domains on serial sections, serial-section domain consistency, cell-type composition, reference-guided domains against the study’s own single-nucleus reference, clustering and quality control on an imaging-based platform, spatially variable genes, cross-platform concordance between two assays of serial sections, and a factual readout. Every system receives the same goal text and input files. The full specification of CoAxBench is in Supplementary Table 1.

### Validation and leakage control

To make sure that no task can be passed by accident with an obviously wrong answer, we floor-tested and ceiling-tested every task family before reporting any agent score. The floor test submits naive answers, such as a naive method, a random answer and a constant number (Supplementary Information), and a task passes this validation only if none of these floor tests passes the task bar. The ceiling test is a reference pipeline that reproduces the source publication’s workflow.

#### Leakage control

We ran every agent in a sandbox with an allow-list of accessible files, so that files with ground truth information, such as the rubric file or the references, cannot reach the agent under test. The input data objects downloaded from the source publications sometimes contain the answer itself, intermediate results, or information about the publication that let an agent reach the answer by a shortcut, so we cleaned each data object to retain only the information necessary to complete the analysis. In addition, since CoAxBench is built upon published datasets, we disabled internet access for all the agents tested, to prevent them from searching online for deposited answers. Finally, we used language models to audit every agent trace for evidence of leakage, as a final guardrail.

### External benchmarks Evaluation

scBench and SpatialBench^16,17^ contain 195 and 159 tasks, of which 6 and 16 are publicly released and the rest are held private, so we ran every system on the public tasks only. LatchBio also released the per-run results of 16 model-harness combinations on these public tasks, which we reused instead of re-running them (Fig. 2c). BiomniBench-DA^18^ releases 50 tasks publicly, and we included only the 20 whose input is a molecular data matrix, because the rest test capabilities ConTexture is not built for, such as clinical and epidemiological inference, genome-wide association analysis and receptor repertoire analysis (Supplementary Note 1; Supplementary Table 1). These tasks are scored by the benchmark’s own LLM judge. On scBench, SpatialBench and BiomniBench-DA, every system ran under a 100-turn limit, except Biomni, whose turn limit cannot be set. On OmicBench^19^, we excluded five tasks that require model checkpoints and databases at fixed paths on the authors’ computing cluster together with the authors’ own tool registry, so that none of the baselines can attempt them. In every case we used the benchmark’s own grader, and only the task text reached the agents. Four OmicBench checks on two tasks name one storage slot while the same rubric declares several equivalent names; for every run of every system we re-ran the upstream check function, unchanged, against each declared equivalent, which changed four verdicts, all for ConTexture on the joint-embedding task.

### Domain skills, adaptive topology and provenance recording

The main analysis agent of ConTexture has three tools: one that executes Python in a persistent Read-Eval-Print Loop (REPL) session, one that retrieves domain skills, and one that dispatches a modality-specific specialist. Domain skills are Markdown documents that contain high-level procedural instructions for a particular bioinformatics step. Calling the skill tool without an argument returns a menu of the skill names with short descriptions, from which the agent loads the skills it needs. Skills written by the skill maker join this menu for the run that generates them. Under the adaptive topology, the main agent is instructed to inspect the data and state the number of modalities before dispatching any specialist. The dispatch tool itself also counts the modalities of the data objects in the shared REPL, and refuses to start a specialist when the data are single-modality. Provenance recording scans the REPL for data objects after every code execution and records, for each object, its structure, data type, storage format, and summary statistics of every data slot. It reports what changed since the previous execution to the tool results so that the analysis agent can catch an unexpected result and adjust accordingly.

The fixed configuration used in every benchmark comparison is the agent with provenance recording, 15 default domain skills and the adaptive topology. The case-study control runs (Supplementary Table 1) used this same configuration on the same backbone model as the adaptive runs, claude-opus-5.

### Skill Evolution

The skill maker runs after the data reporter and before the planner. It has tools to 1) list and read the existing skills and transformations, 2) search Europe PMC^22^, 3) read full-text articles, 4) test a code snippet, 5) record a decomposition, and 6) write a skill. Before writing anything, it first reasons about how the target assay decomposes into existing or new per-modality skills and existing or proposed transformations, and records this decomposition, that is,

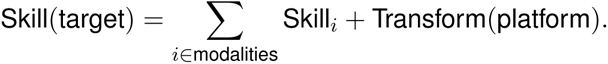

It then writes the missing per-modality skills first and the composed skill for the assay last (Supplementary Note 3). Every code snippet in a skill is tested by running in a separate process on a subsample of the real input, with a limit of 180 seconds, and a code snippet counts as valid only if it runs without an error. Then the composed skill becomes available to the analysis agent so that it can follow it throughout the subsequent analysis. The six transformations we supply cover whole cells to nuclei, fresh-frozen to formalin-fixed paraffin-embedded (FFPE) tissue, dissociated single cells to segmented cells on an imaging platform and to spots or bins, a single modality to a co-assay, and the whole transcriptome to a targeted panel.

### Data reporter, planner and method discovery

The data reporter inspects the input data and generates a detailed report in Markdown format. The skill maker and the planner work from this report. The planner runs on the same backbone model as the main agent, with its own read-only REPL on the data, read access to the skill menu, and a tool for requesting a missing method (an example plan is in Supplementary Note 2). Each method request names the step that needs a new method, the operation and its purpose, and the shape and number of samples the method needs to handle. The method discovery agent runs once per request, with tools to search Europe PMC and GitHub, read a repository’s documentation, install a package, test out the usage on synthetic data, and record its decision with a fitness score from 0 to 5 for each candidate. Unless stated otherwise, the data reporter and the method discovery agent run on `claude-opus-5`^46^. The planner and the method discovery agent have time budgets of 25 and 30 minutes, respectively.

Because installing a method often introduces environment conflicts, we install it into an environment on Python 3.11 that carries minimal scientific packages, so that a published package’s version pins have nothing to conflict with, and we add the analysis libraries afterwards. An installation that fails, fails to import or breaks the analysis libraries is rolled back. The analysis agent is then made aware of the installed method in its system prompt, with a pointer to its usage tutorial, for the subsequent analysis steps.

### Method discovery case study

For method discovery, we used the human hippocampus spatial ATAC-RNA-seq section of ref. 26 (GEO GSE205055), with gene expression (29,293 genes) and chromatin accessibility (56,614 peaks) measured on the same 2,500 spots, a 50 *×* 50 grid of 50 *µ*m pixels. The two tasks were two runs of ConTexture with method discovery switched on and skill evolution off, every agent on `claude-opus-5`, and the method discovery agent given 1,800 s to search, rank, install and test. The input object carried no labels from the source publication; we held out its cluster assignments and used them only afterwards.

The first goal asked for eight spatial domains from gene expression and seven from chromatin accessibility, each layer on its own, the numbers of clusters the source publication reports for the two layers. The method discovery agent ranked five candidates and installed GraphST. For RNA, ConTexture kept genes detected in at least 10 spots, log-normalized using 10,000 counts per spot and selected 3,000 highly variable genes plus 12 canonical cortical and white-matter markers. For chromatin, it kept peaks detected in at least 1% of spots, binarized them, applied term-frequency inverse-document-frequency weighting and latent semantic indexing with 51 components, and dropped the first component (correlation 0.92 with fragment depth), keeping components 2 to 31. Each feature matrix with the spot coordinates went through GraphST for 600 epochs, the latent space was reduced to 20 principal components, and domains were assigned by a full-covariance Gaussian mixture with the requested number of components. Figure 4d shows the five strongest markers of each RNA domain from the one-versus-rest marker table ConTexture wrote. For Fig. 4e,f we computed per spot, from the input object, the log of BCL11B counts per 10,000 and the log of the summed counts per 10,000 of the four peaks within the BCL11B gene body and 2 kb upstream.

The second goal supplied the RNA spatial domain results of the first run in the input object and asked which transcription factors define these spatial domains. The method discovery agent ranked three candidates and installed pychromVAR^42,43^. ConTexture concluded that the peaks are on hg38, because on hg19 the peaks overrun eight chromosome ends and a quarter of peak midpoints lie within 1 kb of a transcription start site on hg38 against 3% on hg19, and downloaded that genome. A factor was called as differential for a domain if, 1) its z-score was higher or lower in the domain than in all other spots by a Wilcoxon rank-sum test with Benjamini–Hochberg correction across the 2,480 factor-domain tests at a false discovery rate of 5%, with an effect size of at least 0.1 in area under the curve above or below chance (357 pairs), and, 2) its own transcript agreed by differential expression or by a positive partial Spearman correlation with its activity across spots. ConTexture identified 7 calls for domain R7 (Fig. 4i). The maps of Fig. 4j are smoothed over each spot’s six nearest neighbors.

### Slide-GoTags case study

Slide-GoTags^47^ builds on Slide-tags^58^, which gives each nucleus of a tissue section a spatial position from a bead array before the nuclei are sequenced one by one. On top of the transcriptome, it reads two further modalities from the same nuclei by targeted long-read sequencing: the genotype at chosen tumor mutations, and the alpha and beta chains of each T-cell receptor. The most variable segment of each chain, the CDR3, is assembled at random in each new T cell, so T cells that share a receptor descend from one ancestor and form a clone. A tumor mutation can produce an altered protein fragment, a neoantigen, which tumor cells display through MHC class I molecules and which a T cell with a matching receptor can recognize.

We used the four sections of one human clear cell renal cell carcinoma (patient RCC_1; Broad Single Cell Portal study SCP3667), with 5,701, 2,802, 4,428 and 1,983 nuclei and 30,489 genes. Sections A and B are a serial pair from one region of the tumor, and C and D a serial pair from the opposite region. We gave each section to ConTexture as one MuData object with three modalities on the same nuclei. We held out the authors’ clustering and cell-type annotations, and used them only afterwards to measure the agreement of ConTexture’s cell types with them (Fig. 5c).

ConTexture ran on `claude-opus-5`, whose training data end in May 2026, whereas Slide-GoTags was published in July 2026, so the model could not have learned the technology, the dataset or analysis procedures. The reproduction goal describes four analysis steps of the source publication at a high level: annotate cell types, summarize the mutation calls, find the T-cell clones that sit closer to NSUN5-mutant tumor cells, and nominate those most likely to recognize the neoantigen, and compare the cells where mutant tumor and the candidate clones meet against the rest of that section. ConTexture annotated each section: it normalized the expression counts to 10,000 per nucleus with a log transform, selected 2,000 highly variable genes, built a 15-neighbor graph on 30 principal components, clustered it with the Leiden algorithm, and labeled the clusters by marker scores and Wilcoxon rank-sum tests^59^, labeling clusters of low complexity as low quality. To nominate clones, it used receptor chains carried by at least three nuclei in a section, measured the median distance from its nuclei to the nearest NSUN5-mutant tumor nucleus, and compared it with random T cells in the section as the null distribution, using a one-sided test with Benjamini–Hochberg correction within the section. ConTexture then nominated the top-ranked unit, a pair of alpha and beta chains (adjusted *p* = 0.025), and then defined the mutant–clone niche in section A as all nuclei within 400 *µ*m of both an NSUN5-mutant tumor nucleus and a nucleus of the nominated clone. ConTexture then compared inside against outside of the niche the gene-program scores of tumor cells and of T cells by Mann–Whitney tests, with Cliff’s delta as the effect size and Benjamini–Hochberg correction. Figure 5i shows four of the seven programs.

The new-discovery goal asked ConTexture to propose a biologically meaningful hypothesis, test it and draw conclusions, given what the reproduction run had established. The system received the four annotated data objects from its own reproduction run. ConTexture hypothesized that expanded clones co-localize in tissue sections and represent a distinct T cell state. ConTexture first defined expanded clones as those whose receptor was carried by three or more nuclei. To test whether clones cluster in space, in each section with enough T cells carrying a receptor chain (A, B and D, section C had only 7 T cells), it computed the share of these T cells whose nearest neighbor among them carries the same clonotype, and compared it with permutations of the clonotype labels within the section, as a one-sided test with Benjamini–Hochberg correction. To compare T-cell states, it scored exhaustion (12 genes) and cytotoxicity (9 genes) on log-normalized RNA, and compared the 265 T cells of expanded clones with the 115 of non-expanded clones by linear regression with sequencing depth and section as covariates. It also repeated this comparison on one median score per clone, to guard against counting the cells of one clone as independent observations, and the difference held for both programs (adjusted *p* = 0.004 and 0.006). Finally, it compared the detection of CD8A or CD8B and of IL7R between the two groups by Fisher’s exact test. All *p* values were corrected by the Benjamini–Hochberg procedure.

### Patho-DBiT case study

We used two Patho-DBiT sections^48^ (GEO GSE274641): a MALT lymphoma section of 8,632 pixels at 20 *µ*m and a mouse brain section of 1,455 pixels at 50 *µ*m. The authors’ clustering labels and their layer annotations were held out of the input. ConTexture ran on `claude-opus-5`. The reproduction goals describe the analysis parts of the source publication at a high level: for the lymphoma section, the tissue structure and cell types, the non-coding RNA layers, and the microRNAs with their regulatory network; for the mouse brain section, the anatomical regions, regional alternative splicing, A-to-I editing across regions, and what the three readouts say together. In all three case studies, each reproduction goal names the targets of the source publication, the genes, microRNAs, pathways and cluster numbers it analyzed, so that the run tests the execution of a specified analysis rather than its discovery; the data description that opens each goal documents the deposited file format, not the results. In the reproduction run on the lymphoma, the method discovery agent ranked BANKSY^49^ first among the clustering methods it compared and installed it. The new-discovery goal asked ConTexture to conceive a biologically meaningful hypothesis, test it and reach a conclusion from the lymphoma object as annotated by its own reproduction run. The rank correlations in Fig. 6f were compared with the published fold change results for each non-coding RNA class^48^.

### Statistics and reproducibility

On CoAxBench and the external benchmarks, each system ran three replicates of every task, each an independent run of the same goal on the same input. Bars and points show the mean over replicates, and error bars indicate the range across replications. We priced the cost of each run from its recorded input, cached-input and output tokens at the provider’s list price (Supplementary Table 1). The statistical tests within the case studies were chosen and run by ConTexture itself, except for the statistics for the agreement with the source publication’s results.

### Use of LLM

In preparing this work, the authors used Claude to improve the writing style and grammar of the manuscript.

### Data availability

No new experimental data were generated in this study and all datasets used are publicly available. The CoAxBench source datasets were obtained from the Gene Expression Omnibus (GEO) under accession codes GSE205055 (spatial ATAC–RNA-seq of the mouse embryo^26^), GSE198353 (SPOTS of the mouse spleen and breast tumor^27^), GSE213264 (spatial CITE-seq of the human tonsil^28^) and GSE263333 (Spatial-Mux-seq of mouse tissues^29^); from Zenodo under records 7480069 (MISAR-seq of the mouse embryonic brain^30^) and 6578047 (Visium and single-nucleus RNA data of human myocardial infarction^31^); from figshare under record 21623148 (processed subsets of the spatial CITE-seq and MISAR-seq data^60^); and from the 10x Genomics public datasets at https://www.10xgenomics.com/datasets (Xenium and Visium sections of human breast cancer^32^). The case-study data are available from GEO under accession codes GSE205055 (the human hippocampus section of the spatial ATAC–RNA-seq series^26^) and GSE274641 (Patho-DBiT^48^), and from the Broad Single Cell Portal under study SCP3667 (Slide-GoTags^47^). The human hippocampus spatial ATAC–RNA-seq data used for method discovery are available from GEO under accession code GSE205055 (samples GSM6206884 and GSM6206885)^26^. The external benchmarks can be accessed at https://github.com/latchbio/scbench (scBench), https://github.com/latchbio/spatialbench (SpatialBench), https://huggingface.co/datasets/phylobio/BiomniBench-DA (BiomniBench-DA) and https://huggingface.co/datasets/omicverse/OmicBench (OmicBench). The CoAxBench tasks, input data, graders and references are available at https://huggingface.co/datasets/anthony-qqq/CoAxBench.

## Code availability

The source code of ConTexture is available at https://github.com/anthony-qu/ConTexture.

## Acknowledgements

This work was supported in part by National Institutes of Health (NIH) grants R01EB036016 (to Q.L.), R01EB037101 (to T.C. and Q.L.), and DP2AI177913 (to Y.D.). The funders had no role in study design, data collection and analysis, decision to publish, or preparation of the manuscript. The content is solely the responsibility of the authors and does not necessarily represent the official views of the NIH. We also acknowledge support from the Packard Fellowship for Science and Engineering (to Y.D.).

## Author contributions

Y.Q., Y.C., N.K., T.C., Y.D. and Q.L. conceived the study. Y.Q. developed ConTexture. Y.Q. and Y.C. designed CoAxBench. Y.Q. ran the benchmark evaluations and the case studies. Y.Q., Y.C., N.K. and S.W. interpreted the results. Y.Q., Y.C., N.K. and Y.X. prepared the figures. All authors contributed to the writing of the manuscript. T.C., Y.D. and Q.L. supervised the work. All authors read and approved the final manuscript.

