## Supplementary Notes for "A self-evolving agentic AI system for spatial multi-omics analysis"

[1]Graduate Group in Genomics and Computational Biology, Perelman School of Medicine, University of Pennsylvania, Philadelphia, PA, USA; [2]Department of Bioengineering, University of Pennsylvania, Philadelphia, PA, USA; [3]Department of Pathology and Laboratory Medicine, University of Pennsylvania, Philadelphia, PA, USA; [4]Department of Computer Science, University of North Carolina at Chapel Hill, Chapel Hill, NC, USA; [5]Department of Computer and Information Science, University of Pennsylvania, Philadelphia, PA, USA; [6]Epigenetics Institute, Perelman School of Medicine, University of Pennsylvania, Philadelphia, PA, USA; [7]Department of Biostatistics, Epidemiology and Informatics, University of Pennsylvania, Philadelphia, PA, USA; [8]Penn Institute for Biomedical Informatics, University of Pennsylvania, Philadelphia, PA, USA. [†]These authors contributed equally. [‡]These authors jointly supervised this work. [*]Correspondence: qlong@upenn.edu


#### Supplementary Note 1: Scope of BiomniBench-DA

BiomniBench-DA releases 50 tasks, each task gives a research question, a data folder, and a language model grader with pre-defined rubrics. We ran ConTexture and every other system on the 20 tasks whose input includes a molecular data matrix (expression, chromatin, protein or metabolite abundance per sample, cell or spot). The remaining 30 tasks were excluded because they test capabilities the system is not built for: two concern the biophysics of protein phase separation, and the others work from clinical, epidemiological or genome-wide association tables, immune receptor repertoires, or summary tables taken from the source papers. The same 20 tasks were used for every system and every backbone model. The 20 tasks scores and the reason each other task was excluded are in Supplementary Table 1 (sheet 8).

#### Supplementary Note 2: Example plan

The plan written by the planner in the Patho-DBiT new-discovery run on the MALT lymphoma section (backbone model `claude-opus-5`). The planner judged that the default environment covers every step, so it wrote no method request and the method discovery agent was not triggered.

```
## Hypothesis and why

**Open goal.** The section is a gastric MALT lymphoma with annotated lymphoma zones and
annotated mucosa. The biologically interesting question that this assay can actually answer,
and that the given clustering did **not** answer, is about the **B-cell clone itself**: MALT
lymphoma is a clonal expansion of post-germinal-centre marginal-zone B cells that arises inside
a chronically inflamed, polyclonal, IgA/IgG-dominated plasma-cell mucosa. A total-RNA library
captures immunoglobulin V-gene and constant-region transcripts, so the immunoglobulin repertoire
is directly readable per pixel.

**Hypothesis (biological).**
*In this section the lymphoma compartments are occupied by a single dominant B-cell clone with a
restricted IGV usage (IGHV1-69/1-69D with IGKV3-20), a kappa-restricted, IgM-biased phenotype,
while the surrounding gastric mucosa carries a diverse, kappa/lambda-balanced, IgA/IgG-dominated
polyclonal plasma-cell repertoire; the clonal signature falls off over the first few pixels
outside the annotated tumour border and the mucosa a few hundred micrometres away is
```

```
repertoire-normal.*

Preliminary looks that make this worth testing (exploration only, not findings): the four
lymphoma clusters contain 2,311 pixels with ~14-20k counts each; IG genes are among the
highest-count features (IGKC 58k, IGHM 23k, 9.7k reads over ~100 IGV genes); kappa/(kappa+lambda) and the
IgM share both separate lymphoma from mucosa; and IGHV1-69D+IGHV1-69+IGKV3-20 carry a visibly
larger share of V reads inside than outside the tumour. All of that must now be tested
properly, with depth and lateral-spillover controls, because each of those quantities also
tracks pixel depth and pixel neighbourhood.

## Tests, in order

**T0 -- Matrix state, per-class depth, and the gene-level matrix (setup, no claim).**
Verify `X == layers['counts']`, fractional quarters present and not rounded; per-modality depth
table; build the gene-level matrix by summing exon+transcript columns per `var['gene']` with a
sparse indicator (guide: `spatial_total_rna_ncrna` Step 3). Record which ncRNA classes fail the
median->=5-counts rule (Y-RNA, rRNA, scaRNA, vault-RNA, and miRNA at the boundary) and therefore
enter only as pseudobulk. All IG quantities below are computed from **raw counts summed over
exon+transcript features of the gene**, never from lognorm values, because every statistic is a
ratio of two count sums in the same pixel.

**T1 -- Is the lymphoma repertoire clonally restricted?**
Compared: summed IGV-gene counts in the 2,311 `is_tumor` pixels vs the 6,321 non-tumour pixels,
over the ~52 IGV genes with >=50 total counts.
Statistics: (a) per-gene 2x2 Fisher exact test (gene reads vs all other V reads) x (tumour vs
rest), BH-corrected, reported with odds ratio; (b) Shannon entropy and Simpson index of V-gene
usage per compartment, **rarefied** by multivariate-hypergeometric subsampling to the smallest
compartment's V-read total (1,000 draws, mean +/- 95% interval) so that diversity is not a
depth artefact; (c) kappa/(kappa+lambda) from IGKC vs IGLC1/2/3/7 with a binomial CI per compartment; (d) IGH
isotype composition (IGHM/D/G1-4/A1/A2/E) per compartment.
Supports: one or two V genes with BH-q < 0.05 and OR > 1.5 in tumour, rarefied entropy lower in
the three lymphoma zones than in every mucosa compartment, kappa share and IgM share highest in the
lymphoma core. Refutes: no V gene passing correction, or entropy indistinguishable between
lymphoma and mucosa -- which would mean the section's Ig signal is dominated by infiltrating
polyclonal plasma cells and the clone is not detectable at this depth.
Operations: sparse column sums by gene, `scipy.stats.fisher_exact`, BH via
`statsmodels.stats.multitest`, numpy rarefaction. Guides: `ncrna_class_counts` (feature
filtering, never round the quarters), `differential_expression` / `de_ranking` (rank by the
statistic, and state that with one section significance is a statement about pixels).

**T2 -- Define the clonal signature without circularity, and map it.**
The clone set is fixed as the V genes passing T1 **using tumour pixels only** to choose them
(top V genes by within-tumour share, then locked); the non-tumour pixels are never used to
define it. Build per pixel `clonal_V`, `total_V`, `clone_frac = clonal_V/total_V`, and add them
as new obs columns. Plot the spatial map of `clone_frac` (pixels with >=1 V read), of
`total_V` per 10k, of kappa share and of IgM share.
This test is descriptive/visual; it exists so the reader can see the geometry that T3 models.

**T3 -- Does the clonal signature extend beyond the annotated tumour border, and is any gradient
real or lateral spillover?**
Compared: among non-tumour pixels with >=1 IGV read (n~2,837, 4,916 V reads), the binomial
outcome (clonal V reads, non-clonal V reads) against Euclidean grid distance `d` to the nearest
`is_tumor` pixel.
Statistics: binomial GLM `clone_frac ~ d + log10(depth)`, Pearson-scale (quasi-binomial)
standard errors; then the same GLM **with compartment (`cell_type`) dummies added**, and the
same GLM fitted **within each compartment** with >=80 informative pixels. Also the parallel GLM
for IgM share among IGH constant-region reads (n~5,031 pixels with >=3 IGH reads).
Two nested controls, both required before any claim:
 - *Depth*: `log10(nCount_Spatial)` in every model; report its coefficient.
 - *Lateral spillover / diffusion*: quantify the assay's own bleed length by the mirror
   measurement -- gastric epithelial marker density (MUC5AC, GKN1, TFF1, TFF2, PGC, MUC6, LIPF,
   ATP4A/B, per 10k) inside tumour pixels as a function of distance to the nearest epithelial
   pixel. If the clonal gradient and the epithelial bleed gradient have the same shape and decay
   length, the outward clonal signal is spillover, not infiltration, and I will say so.
 - *Spatial null*: 500 random rigid translations/rotations of the tumour mask on the grid; the
   null distribution of the distance coefficient gives an empirical p-value that is not
   inflated by spatial autocorrelation, which the GLM's independence assumption violates.
Supports genuine peritumoural extension: a negative distance coefficient that survives depth
```

```
adjustment, survives compartment adjustment, is reproduced within at least one compartment, and
is steeper/longer-ranged than the epithelial bleed profile.
Refutes it: the coefficient vanishes once compartment identity is in the model (i.e. the
gradient is "which tissue compartment the pixel is in", not "how far from the tumour"), or it
matches the epithelial bleed profile, or it falls inside the translation null. **Exploration
already suggests the compartment-adjusted coefficient is weak**, so I expect this test to
qualify rather than confirm the naive gradient, and the write-up will report the qualification
as the result rather than hiding it.
Additional decomposition, because the ratio can move for two reasons: report **absolute clonal V
per 10k** and **absolute non-clonal V per 10k** by distance bin. If clonal density is flat and
only non-clonal density rises with distance, the correct statement is "the polyclonal
plasma-cell background increases away from the tumour", not "the clone decreases" -- that
distinction is part of the deliverable.
Operations: ‘scipy.spatial.cKDTree‘, ‘statsmodels‘ GLM binomial with ‘scale=’X2’‘, numpy
permutation of the mask. All standard tools.

**T4 -- Class-composition and intron-retention sanity check (context, secondary).**
CLR across the 13 class totals (exon, transcript, 11 ncRNA modalities) per pixel, tumour vs
rest, with ‘rho(share, depth)‘ reported next to every column, per ‘ncrna_class_counts‘ Steps 5-6;
plus ‘frac_transcript‘ per compartment. Purpose: to state explicitly whether the Ig findings
could be a by-product of a global compositional or RNA-integrity difference between compartments
(exploration shows ‘frac_transcript‘ is ~0.78 everywhere, so I expect this to be a negative
control). Reported as context with its depth caveat, not as a headli
```

### Supplementary Note 3: Example skill composition

Excerpts from the transcript of the skill maker in the Patho-DBiT reproduction run on the MALT lymphoma section (backbone model `claude-opus-5`); absolute file paths are shortened. The skill maker read the default per-modality skills and transformations, recorded a decomposition of the assay into existing skills, transformations and one new per-modality skill for non-coding RNA counts, wrote that new skill, and then composed the skill for the whole assay. The last excerpt is the table at the end of the composed skill, which gives the origin of each section: *copied* from a default skill, *adapted* from one, *transformed* by a transformation, taken from the *literature*, or *inferred* by the skill maker.

#### Skills read

```
[turn 5] read_skill({"name": "preprocessing"})
[turn 5] read_skill({"name": "cell_typing"})
[turn 6] read_skill({"name": "spatial_analysis"})
[turn 7] read_skill({"name": "mudata_conventions"})
[turn 8] read_skill({"name": "differential_expression"})
[turn 9] read_skill({"name": "de_ranking"})
[turn 10] read_skill({"name": "single_cell_to_spot"})
[turn 11] read_skill({"name": "fresh_frozen_to_ffpe"})
[turn 12] read_skill({"name": "single_modality_to_coassay"})
[turn 13] read_skill({"name": "matrix_state"})
[turn 14] read_skill({"name": "pathway_enrichment"})
[turn 15] read_skill({"name": "cross_modal_integration"})
```

#### Decomposition

```
[turn 31] DECOMPOSITION: target=spatial_total_rna_ncrna primitives=[preprocessing(existing), matrix_state(
    existing), cell_typing(existing), spatial_analysis(existing), differential_expression(existing),
    de_ranking(existing), mudata_conventions(existing), pathway_enrichment(existing), NEW:small_ncrna_mirna]
```

```
      transforms=[single_cell_to_spot(existing), fresh_frozen_to_ffpe(existing), single_modality_to_coassay(
     existing)] gap=No skill covers a per-class non-coding-RNA / microRNA count matrix, nor the exon-vs-
     transcript (spliced/unspliced) feature split of an in-situ-polyadenylated total-RNA spatial library, nor
      the miRNA-gene/pathway correlation step.
```

#### New skill and composed skill written

```
[turn 32] Written: .../evolved/small_ncrna_mirna.md. 1 code block(s) were labelled UNTESTED inside the file.

[turn 36] Written: .../evolved/spatial_total_rna_ncrna.md.

[turn 37] Target skill: ‘spatial_total_rna_ncrna‘ (= preprocessing + cell_typing + spatial_analysis +
     differential_expression/de_ranking + mudata_conventions + pathway_enrichment + NEW small_ncrna_mirna,
     transformed by single_cell_to_spot + fresh_frozen_to_ffpe + single_modality_to_coassay).
```

#### Origin of each section of the composed skill

```
## Provenance

| section | kind | source |
| --- | --- | --- |
| Why this matters | transformed | single_cell_to_spot |
| Step 1: Inspect the object and confirm alignment | copied | mudata_conventions |
| Step 2: Split the rna matrix by feature type and build the gene-level matrix | transformed |
     fresh_frozen_to_ffpe |
| Step 3: QC for pixels, not cells | transformed | single_cell_to_spot |
| Step 4: Normalise, embed, and cluster into spatial domains | adapted | preprocessing |
| Step 5: Markers, cell types, and the tumour region | adapted | cell_typing |
| Step 6: Write the shared labels into every modality | copied | mudata_conventions |
| Step 7: The non-coding RNA layers | adapted | small_ncrna_mirna |
| Step 8: microRNAs -- detection, mapping, contrast, gene network, pathways | adapted | pathway_enrichment |
| Traps specific to this assay | inferred |  |
```

### Supplementary Note 4: Example provenance record

One turn of a CoAxBench run (backbone model `deepseek-v4-flash`) that asks for a spatial-variability score for every genomic bin of the H3K4me3 layer of a Spatial-Mux-seq section, reproduced verbatim from the run transcript. In the preceding cell the main agent wrote the score into the data object and then ran a check that failed, so the output of that cell showed only the error. The provenance record appended to that output reports that the score column was nevertheless added, with its distribution. In its next turn the main agent concluded from this record that the assignment had succeeded and the error lay in the check, and it then fixed only the check rather than recomputing or reassigning the score.

#### Provenance record

```
[STATE] turn 21
mdata: MuData 2221 obs, mods [’rna’, ’prot’, ’h3k27me3’, ’h3k4me3’]
  + mdata.h3k4me3.var[’svg_score’] float64 min -0.03146 q1 -0.003413 med -0.002376 q3 0.002998 max 0.2414 |
     mean 0.003176 sd 0.01474
```

##### Main agent, next turn

```
‘svg_score‘ assignment succeeded (STATE shows var[’svg_score’]: min -0.031, max 0.241) -- the error was in my
      sanity-check line (‘rank() < 0.5‘ is always False; rank() returns 1..n). Fixing the check and
     completing the SAVE EARLY:
```

#### Supplementary Table 1: Benchmark tasks, data and per-run results

Supplementary Table 1 is provided as a separate Excel file with ten sheets.

- *1 Tasks*, every check of the 35 CoAxBench tasks, with its metric and pass threshold.
- *2 Datasets*, the source publication, accession, platform and modalities of each CoAxBench dataset.
- *3 Main results*, for each task, system and check, the number of the three replicates that passed the check, and the mean task score of the system on that task (Fig. 3b,c).
- *4 Ablation*, the task score of each configuration and replicate (Fig. 3d).
- *5 Backbones*, the score and cost per task of each system on different backbone models, on CoAxBench and BiomniBench-DA (Figs. 3e and 2g).
- *6 Prices*, the price per million tokens used to compute every cost.
- *7 scBench SpatialBench*, the outcome of each task for each system, backbone model and replicate (Fig. 2a–c).
- *8 BiomniBench-DA*, the scope decision for every released task and the judge score of every run, one row per task, system and replicate, blank where the run delivered no report (Fig. 2d–f).
- *9 OmicBench*, the outcome of every check that no naive answer passes (1,536 checks), for each system and replicate, with the task score, its naive floor and the score above the floor (Fig. 2h–j).
- *10 Fixed vs adaptive*, the three reproduction goals of Figs. 5 and 6 rerun with the fixed configuration used in every benchmark comparison and with two general coding agents, the Claude Code harness and mini-swe-agent. The performance is evaluated by quantitative agreement metrics with the author’s deposit annotations / results.
